# Socialising with weakly electric fish: Investigating signal interference and echoing behaviour during robot-fish interactions

**DOI:** 10.64898/2026.12.14.773880

**Authors:** Nils Weimar, Moritz Maxeiner, Mathis Hocke, Emily M Wong, Tim Landgraf, Gerhard von der Emde

## Abstract

Weakly electric fish use electric organ discharges (EODs) for active electrolocation and electrocommunication. In African mormyrids, neighbouring fish frequently engage in interactive electrical behaviours, including fixed-latency echo responses and EOD synchronisation. These behaviours have been proposed to function either as a jamming avoidance response (JAR), reducing interference with electrolocation, or as a form of social communication. To investigate these alternatives, we used an electrogenic biomimetic robot capable of detecting and responding to live fish EODs in real time, allowing us to experimentally manipulate electrical robot-fish interactions. We examined the responses of 15 *Mormyrus rume* under four experimental conditions that varied the persistence of interference and subsequent electrical displays, alongside a baseline playback condition. We quantified echoing behaviour, latency to the first echo event and robot-fish distance, and assessed the consistency of individual responses of the fish across conditions. Prior or transient jamming neither increased the proportion of time fish spent echoing, nor did it generally accelerate the initiation of echo responses. In contrast, continuous, experimentally imposed jamming almost completely suppressed echoing and significantly delayed its onset. Robot-fish distances also differed across conditions, with fish maintaining greater distances during continuous jamming than during other conditions. Echoing behaviour was highly repeatable among individuals across conditions permitting electrical interaction while robot-fish distance showed low repeatability across treatments. These findings do not support the hypothesis that echoing primarily functions as a direct JAR in *M. rume*. Instead, echoing may serve a communicative function, potentially contributing to social interaction and cohesion. Continuous interference may impair the detection or communicative value of conspecific EOD signals, thereby reducing interactive behaviour. Our study demonstrates how a responsive electrogenic biomimetic robot can enable experimental investigation of electrical interactions in weakly electric fish.

## Introduction

For animals inhabiting visually constrained environments, such as dark or turbid habitats, non-visual sensory modalities can provide essential information about the surrounding environment and nearby conspecifics (Borghezan et al., 2021; Worm et al., 2021). To live in such habitats, African mormyrid weakly electric fish have evolved an active electric sense that serves both environmental sensing and intraspecific communication (von der Emde et al., 2010; Crampton, 2019). Their tail-based electric organ produces brief electric discharges (EODs) at irregular intervals, generating an electric field that enables detection of objects through local distortions of the self-generated field, a process known as active electrolocation (Moller, 1995; von der Emde et al., 1999; von der Emde et al., 2010; Crampton, 2019). In addition to the mormyromast electroreceptors involved in active electrolocation, mormyrids possess so-called knollenorgans that are highly sensitive to foreign EODs and provide the basis for electrocommunication (Derbin & Szabo, 1968; Baker et al., 2013). Mormyrid electrocommunication relies not only on the waveform of the individual EODs but also on their temporal organisation. Whereas EOD waveforms are relatively stable and can convey information about species, sex and individual identity (Hopkins & Bass, 1981; Nagel et al., 2018; Carlson et al., 2000), the intervals between successive discharges are highly variable and can change rapidly with behavioural context (Carlson & Hopkins, 2004; Baier & Kramer, 2007; Gebhardt et al., 2012). This temporal flexibility allows mormyrids to encode information in EOD sequences and to respond rapidly to the electrical signals of nearby conspecifics.

One striking form of such interaction is the mormyrid echo response, in which a fish produces an EOD at a characteristic short latency following a conspecific discharge (Bell et al., 1974; Russel et al., 1974). Repeated reciprocal responses can result in periods of EOD synchronisation between interacting individuals (Worm et al., 2018b). These interactive electrical behaviours have been proposed to serve several functions. They may facilitate social attention and group cohesion by allowing individuals to selectively address a nearby conspecific for the exchange of information (Arnegard & Carlson, 2005; Worm et al., 2018b). More recently, echoing has also been proposed to contribute to collective sensing, whereby the timing of EODs between neighbouring fish may coordinate sensory sampling and reduce signal overlap, potentially extending electrolocation capabilities within a group (Pedraja & Sawtell, 2024). Thus, interactive electrical behaviour may simultaneously involve social and sensory functions, but its precise functional significance remains unresolved.

Jamming avoidance represents another possible explanation for the precise temporal coordination observed during these interactions. Because mormyrids use EODs for both active electrolocation and electrocommunication, simultaneous discharges from nearby fish have the potential to interfere with sensory processing (Heiligenberg et al., 1978; Capurro et al., 1999). In South American gymnotiforms, such interference has led to to the evolution of well-characterised jamming avoidance responses (JAR), in which fish adjust the timing or frequency of their EODs to reduce overlap with those of nearby conspecifics (Watanabe & Takeda, 1963; Bullock et al., 1972; Heiligenberg, 1980). Wave-type species achieve this by shifting their discharge frequency away from that of a neighbouring fish (Heiligenberg, 1980), whereas pulse-type species can temporarily alter their discharge intervals to offset successive EODs and reduce the probability of repeated EOD coincidences (Capurro et al., 1999; Caputi et al., 2005). Whether comparable mechanisms are required in mormyrids is less clear. Unlike South American pulse-type species, which emit pulses at intervals of low variability (Capurro & Malta, 2004), African mormyrids produce EODs at highly variable and unpredictable intervals (Moller, 1995), reducing the likelihood of prolonged sequences of coinciding discharges. Nevertheless, echoing and EOD synchronisation have previously been proposed to reduce interference between the EODs of interacting fish. This raises an important functional question: are these behaviours elicited by electrical interference, or do they primarily serve social or sensory functions unrelated to jamming avoidance?

Addressing this question in natural interactions is challenging. Natural dyadic interactions between mormyrid fish rarely involve pronounced jamming (Weimar et al., 2025). In addition, the variable timing of mormyrid EODs makes it difficult to reconstruct extended sequences of interactions and reliably determine the sender of each discharge. Although automated approaches for assigning EODs to individual fish are beginning to facilitate larger-scale analyses (Pedraja et al., 2021), comprehensive analysis of natural interactions remains technically demanding and often requires substantial manual verification (Weimar et al., 2025). In addition, naturally occurring jamming cannot easily be manipulated independently of the social and behavioural context in which it arises. Consequently, it is difficult to determine whether echoing follows jamming, contributes to its avoidance, or instead reflects an independent social interaction.

Biomimetic robots provide a means of overcoming these limitations by allowing electrical signals and behavioural responses to be controlled independently and reproduced across experimental trials. In an interaction between a single fish and an electrogenic robot, the sender identity of every EOD is unambiguous since the timing of all robot-generated discharges is known. This allows for the efficient collection and analysis of complex datasets. In addition, it facilitates the deliberate introduction of EOD jamming and monitoring of the fish’s subsequent electrical and locomotor responses under standardised conditions. More generally, robotic models have been used to investigate the sensory cues underlying social behaviour and the emergence of coordinated interactions by allowing specific components of an animal’s phenotype or behaviour to be manipulated independently (Krause et al., 2011; Romano et al., 2019; Bierbach et al., 2020). For example, realistic visual features, such as eyes, combined with natural movement patterns increase the acceptance of robotic fish by Trinidadian guppies (Landgraf et al., 2016), while larger robotic leaders are followed more closely than smaller ones (Bierbach et al., 2020). Furthermore, robots that adjust their behaviour in response to the actions of live fish elicit longer following behaviour than non-responsive robots (Maxeiner et al., 2023). In mormyrids, this approach is particularly valuable because electrical signals can be manipulated independently of visual and locomotor cues. Previous studies have shown that electrical playback alone is sufficient to recruit *Mormyrus rume* and elicit social interactions in the absence of corresponding visual or movement cues (Donati et al., 2016; Worm et al., 2018a).

More recently, we closed the feedback loop between fish and robot at the level of electrocommunication, enabling real-time echo responses to the fish’s EODs. This provided the basis for systematically investigating deliberate jamming and EOD synchronisation. To test the functional significance of interactive electrical behaviours, we exposed individual *M. rume* to a biomimetic electrogenic robot displaying four distinct electrical patterns: (1) jamming the fish for one second followed by echoing all its EODs, (2) jamming the fish followed by a static playback sequence, (3) echoing all EODs without prior jamming, or (4) continuously jamming all EODs for an extended period. Using this approach, we tested two alternative hypotheses regarding the function of echoing behaviour. First, if echoing primarily reflects a direct response to jamming similar to the classical JAR, fish should initiate echo responses immediately after jamming and spend more time echoing the robot than in conditions without prior jamming. Additionally, they should show the highest amount of echoing during constant jamming as they attempt to avoid ongoing interference. Second, if echoing rather functions as a social cue that promotes coordinated movement, fish should exhibit greater locomotor alignment with the robot during echoing, regardless of prior jamming, and show reduced alignment in both the static playback and constant jamming conditions.

## Methods

### Animals

We conducted experiments using captive-bred *Mormyrus rume proboscirostris*, approximately 3 years of age, housed in groups of 9-10 individuals in large 400-500 l holding tanks at the Bonn Institute for Organismic Biology. Tanks were maintained under controlled conditions (12:12 h light:dark cycle; 25 ± 1 °C; 150 ± 5 µS/cm conductivity) and equipped with ample shelters, natural plants, and gravel. Fish were fed *ad libitum* with defrosted chironomid larvae at least five times per week. For the experiments, we randomly selected 15 naïve individuals (five from each of three separate holding tanks), ranging from 9.72 to 12.04 cm in standard length (SL, measured from the tip of the snout to the caudal base). Sex was not determined, as the fish were small and unlikely to be sexually mature due to the absence of seasonal conductivity changes, which are typically required to induce gonadal development in this species (Moller et al., 2004; Schugardt and Kirschbaum, 2004).

### Ethical Statement

All experiments complied with German animal welfare legislation and were approved by the state authority (LANUV NRW, reference number: 81-02.04.2020.A432). We followed the animal welfare regulations of the University of Bonn, as well as the ‘Guidelines for the ethical treatment of nonhuman animals in behavioural research and teaching’ (ASAB, 2026). Additionally, we implemented recommendations outlined by Moritz et al. (2024) to ensure high welfare standards in scientific fish husbandry.

The study involved non-invasive behavioural observations. Fish were handled only when transferred between their housing and experimental tanks. Handling was kept to a minimum, using soft mesh nets and minimising air exposure. Water parameters were monitored to ensure consistent conditions and fish were given sufficient time to acclimate before experiments.

### Experimental setup and procedures

All experiments were conducted in a 120×100 cm tank (water level: 10 cm), mounted on an aluminium rack. Water conditions matched those of the holding tanks (25 ± 1 °C, 150 ± 5 µS/cm). To prevent fish from clustering in corners, flexible PVC plates rounded off the edges, promoting more uniform space use. The lab remained dark during experiments to minimize disturbances, with moonlight-LEDs providing illumination to mimic the natural dim-light habitats of mormyrids, ensuring conditions suitable for their activity patterns and optimizing contrast for video analysis. A two-wheeled robot unit, moving on a transparent platform beneath the tank, carried a neodymium magnet directed toward the base plate of the experimental tank. Inside, this magnet aligned with the magnetic base of a biomimetic fish replica, directly coupling the robot’s movement to the replica. The replica, adapted from a commercially available fishing lure, was equipped with a pair of carbon electrodes for electrical signal emission (Fig. 1A). Its size (SL = 10.5 cm) matched the average SL of test fish (10.65 ± 0.79 cm). The robot followed a correlated random walk: its direction was continuously perturbed by zero-mean Gaussian angular noise, with trajectories reflected at the tank boundaries to maintain a distance of 5 cm from the walls. Two cameras tracked its movements: One on the floor, facing upward to record the robot’s position through the transparent platform, and one fixed above the setup to track replica movement within the tank and monitor the following behaviour of the live fish (Fig. 1B).

**Figure 1:**
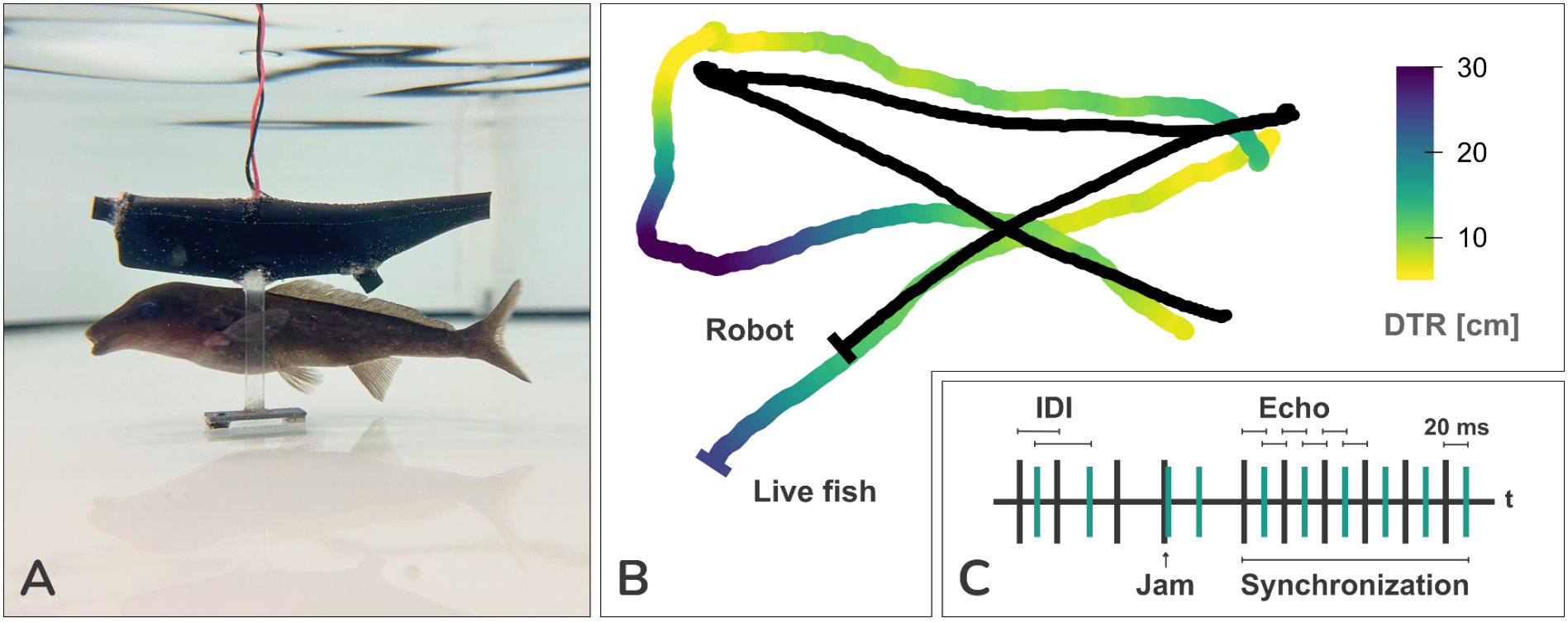
Overview of robot-fish interactions. **A** Biomimetic fish replica with built-in carbon electrodes for electric signal emission alongside a live *Mormyrus rume*. **B** Exemplary movement path of a live fish in response to the robot (black) moving in a random zig-zag pattern. The color gradient (yellow to purple) indicates the fish’s distance to the robot (DTR), illustrating its following behaviour (see also Fig. 3). **C** Schematic timeline of an electrical interaction, with vertical bars representing color-coded EODs of a live fish (black) and the robot (green). Inter-discharge intervals (IDIs) denote the time between consecutive EODs of the same sender. Jamming occurs when two EODs overlap within < 1.5 ms. Echo responses follow a fixed latency (∼20 ms in *M. rume*), and mutual echoing can lead to time-locked synchronised EOD sequences. (C) modified from Weimar et al., 2025.

Electrical signals were recorded using a multi-electrode array of four carbon electrode pairs distributed along the tank walls. Each electrode was enclosed in a water-permeable PVC cage to prevent direct fish contact, which pilot tests showed could cause signal clipping. Signals were amplified (Brownlee Precision Model 440) and subsequently A/D-converted and recorded at a sampling rate of 50 kHz using our custom signal processing unit, the ElectroFish Interface (EFI). As the application of the EFI in this experimental context was still being optimized, recordings were simultaneously verified using a standard data acquisition system (CED Power 1401, Cambridge Electronic Design) and Spike2 software (version 10.07; Cambridge Electronic Design) to ensure data accuracy. To generate and emit electrical signals via the fish replica, its carbon electrodes were connected to a stimulus-isolation unit (Model 2200, A-M Systems, Carlsborg, WA), which uses internal batteries and a photocoupler, to galvanically separate the sensing and emitting circuits from each other. The EFI generated a template signal with the duration and EOD amplitude matching that of a live *M. rume* of similar size, obtained by averaging 20 EODs from a randomly selected individual corresponding to the replica’s dimensions. It can operate in different configurations, enabling signal playback with predetermined EOD sequences (open-loop) or real-time responses to the electrical activity of live fish (closed-loop). During real-time interactions, the EFI adjusts its signal with specific response latencies, e.g. to jam the live fish’s EOD (short latency causing EOD overlap) or mimic the mormyrid echo response (around 20 ms latency), facilitating EOD synchronisation (see Fig. 1C).

Behavioural experiments were initiated by placing the focal fish inside an opaque cylinder, randomly positioned in one of the tank corners. After a one-minute acclimation period, during which the robot was already moving within the arena, the cylinder was removed, and video and electrical signal recordings commenced. All fish were tested in four experimental trials, each consisting of a 15-second Baseline phase and a 30-second Treatment phase. The Baseline phase was identical across all trials, during which the robot emitted a static playback sequence of EODs (‘Direct-Playback’). This playback was a randomly selected 15-second segment from a 60-second recording of a live individual during novel exploration of the experimental tank. This sequence provided a naturalistic stimulus and increased the likelihood of attracting the focal fish, as exposure to unfamiliar surroundings can increase social cohesion and shoal density in fish (Davis et al., 2017; Kleinhappel et al., 2019).

The Treatment phase followed the Baseline phase and varied across trials. Each fish experienced four experimental conditions (‘Jam-Echo’, ‘Direct-Echo’, ‘Jam-Playback’, and ‘Constant-Jam’) once, presented in a randomised order across four trials. A key feature of the electrogenic robot was its ability to detect the focal fish’s EODs and respond to them in real-time, with its electrical response determined by the selected behavioural mode. The four treatment conditions differed in how the robot responded to the fish’s electrical activity. In the ‘Jam-Echo’ condition, the robot initially jammed all EODs emitted by the focal fish for 1 s, with a response latency of 0.5 to 1 ms after EOD detection. Given that EODs of *M. rume* last approximately 1.5 ms on average, this short latency caused the robot’s discharges to overlap temporally with those of the focal fish, thereby producing jamming. This was followed by 30 s of continuous echoing, during which the robot responded to every detected fish EOD with a latency of 20 ms. When fish responded to the robot’s EODs in turn, this reciprocal exchange produced sequences of EOD synchronisation, with fish and robot discharges occurring at consistent intervals and maintaining a stable temporal relationship (Fig. 2A). In the ‘Direct-Echo’ condition, the robot immediately began responding to all detected fish EODs with a latency of 20 ms, without prior jamming. In the ‘Jam-Playback’ condition, the robot jammed all fish EODs for 1 s, after which it emitted a randomly selected 30-s segment from the same 60-s recording used to generate the Baseline playback, without responding to the fish’s subsequent EODs. Finally, in the ‘Constant-Jam’ condition, the robot continuously jammed all EODs emitted by the focal fish throughout the 30-s Treatment phase. Throughout all four conditions, the robot maintained the same random zigzag swimming trajectory.

**Figure 2:**
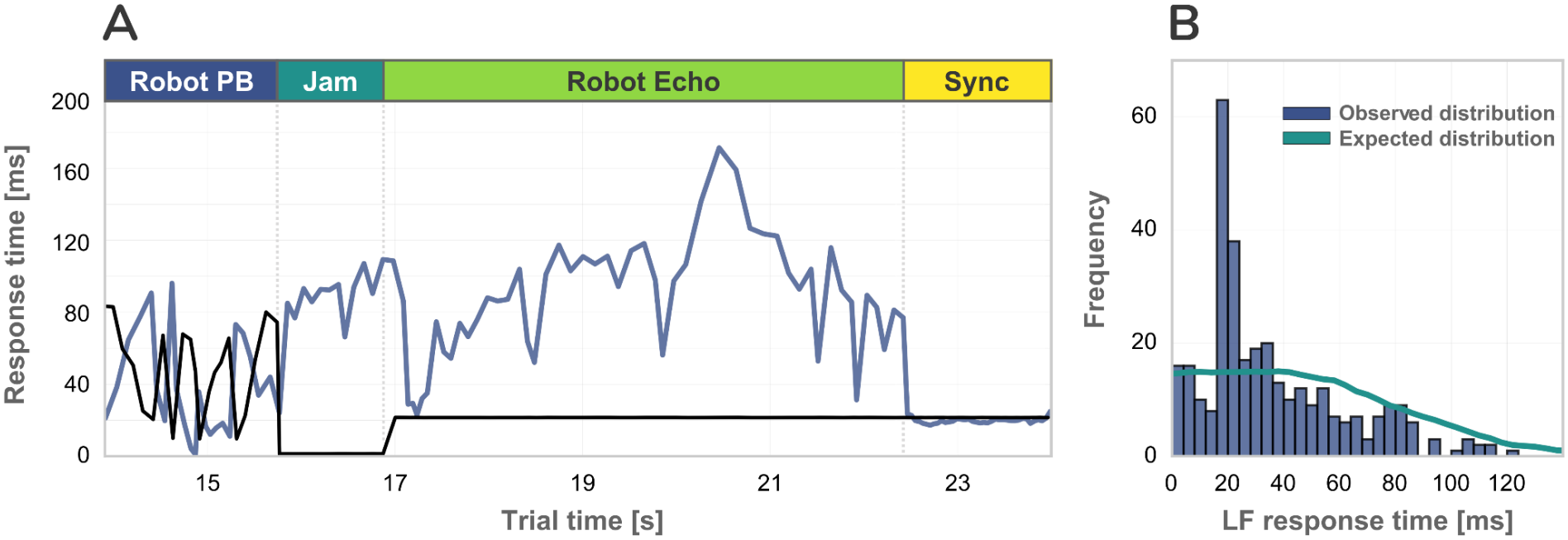
Exemplary signal responses of live fish (*Mormyrus rume*; LF) to robot-generated electrical behaviours. **A** Mutual response times (ms) between consecutive EODs of LF #5 (blue) and the robot (black), with color-coded bars indicating different experimental conditions. During static robot playback (PB) in the baseline phase, response times are highly variable, reflecting a lack of interaction. Under jamming, the robot responds to fish EODs with fixed latencies of 0.5–1 ms, while during unilateral echoing, it emits signals with a constant 20 ms latency. In both cases, the fish’s response times remain variable. When the LF starts to reciprocally echo the robot at ∼20 ms intervals, their signals become time-locked, resulting in EOD synchronisation and forming a stable line at *y* = 20 ms (Sync). **B** Histogram of EOD response time frequencies of LF #11 to the robot’s electrical playback signals. The green line represents the expected distribution if fish EODs were independent of robot signals. A peak at ∼20 ms indicates frequent echo responses of the LF. Bin size: 4 ms.

After completing all of their respective trials, each fish was measured and weighed to determine its SL and body condition score (BCS). The BCS was calculated using Fulton’s condition factor: BCS = 100 * W / SL^3, where W is body weight (g) and SL is standard length (cm).

### Data analysis

The identification and quantification of electrical interactions followed the general approach described in Weimar et al. (2025), with adaptations to account for the experimental conditions and electrical protocols used in the present robot study. Prior to analysis, time stamps and sender identities (focal fish or robot) were extracted from the electrical recordings for all recorded EODs. A custom Python script was then used to identify echo responses based on inter-signal intervals between EODs from different senders. Previous studies have reported echo response latencies in *M. rume* ranging from a narrow 20-22 ms window (Carlson, 2002) to broader distributions under interactive electrical playback conditions (Worm et al., 2017). In our study, response time histograms for all fish consistently showed echo response latencies within a 15-22 ms range, with clear peaks around 19-20 ms (Fig. 2B). We therefore applied a 15-22 ms latency window, encompassing the observed peaks and capturing the broader range of echo response latencies while minimising the inclusion of unrelated intervals. To distinguish sustained echoing from isolated, sporadic responses, we defined echo events as sequences of at least five echo responses from a fish towards the robot, allowing for a maximum of one interruption within the sequence. Under interactive robot echoing conditions, reciprocal echo responses by the fish and the robot resulted in sequences of EOD synchronisation. These sequences were captued within the same event-based approach rather than treated as a separate behavioural category. For each experimental condition and fish, the durations of all identified echo events were summed and expressed as a percentage of the total condition duration. The latency to the first observed echo response of the focal fish was also determined separately for each condition.

Video recordings were synchronised with the electrical recordings using an LED marker triggered by the CED data acquisition system for 1 s every 5 s after trial initiation. The LED was positioned just outside the experimental arena but remained visible in the video frame. Its activation time stamps were simultaneously recorded by the CED system. Electrical recordings from the CED and EFI systems were later synchronised by matching the recorded EOD sequences. Fish and robot movements were tracked using SLEAP (Social LEAP Estimates Animal Poses), an open-source deep-learning framework for multi-animal pose tracking (Pereira et al., 2022), which was adapted for tracking *M. rume*. Cartesian coordinates and body orientations were extracted for each video frame, with manual corrections applied where necessary. Robot-fish distances were calculated for each frame as Euclidean distances between the centroid coordinates of the fish and robot (Fig. 3).

**Figure 3:**
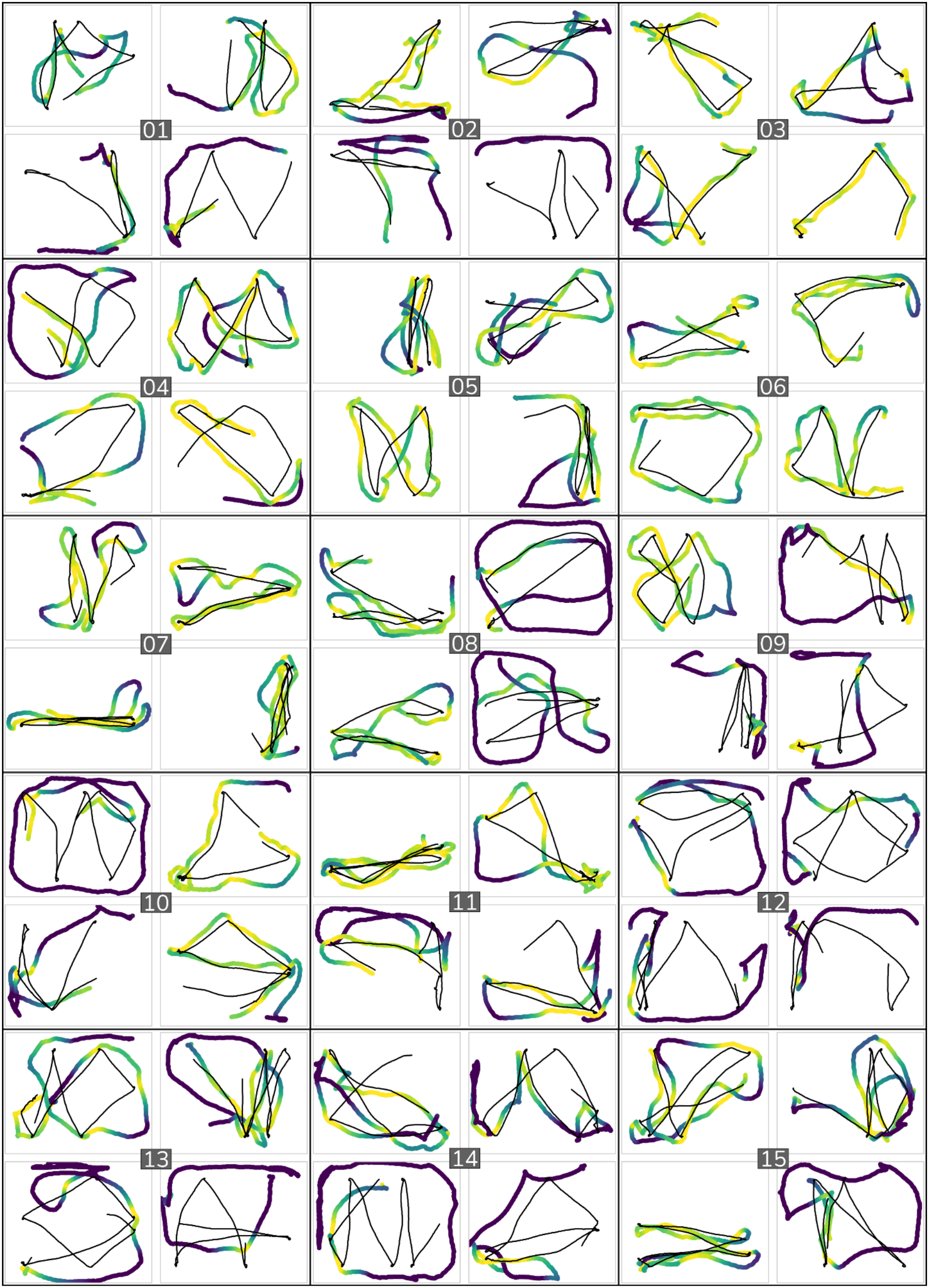
Movement paths of *Mormyrus rume* (*n* = 15) in response to a biomimetic fish robot (black) moving in a random zig-zag pattern. Color gradients represent following behaviour, with greater robot-fish distances (≥ 30 cm) shown in purple, transitioning through blue and green to yellow for shorter distances (≤ 5 cm). Fish were exposed to four robot-generated electrical behaviours visualized in a 2 × 2 grid - Jam-Echo, Direct-Echo, Jam-Playback, and Constant-Jam - each presented to the fish for *t* = 30 s in a randomized order.

### Statistical analysis

All statistical analyses were performed in Python 3.13.2 (Python Software Foundation) using the packages pandas, numpy, statsmodels, lifelines, matplotlib, and scipy. All statistical tests were two-tailed, with a significance level of α = 0.05.

Differences in mean robot-fish distance and the proportion of time fish spent echoing across the Baseline (Direct-Playback) and four treatment conditions (Jam-Echo, Direct-Echo, Jam-Playback and Constant-Jam) were analysed using non-parametric tests for repeated-measures data, as the data did not meet the assumptions of normality. For robot-fish distance, overall differences among conditions were assessed using a Friedman test, followed by pairwise Wilcoxon signed-rank tests with Bonferroni correction. For the proportion of time spent echoing, the Constant-Jam condition was excluded from the initial Friedman test and the subsequent pairwise comparisons among the remaining conditions, because echoing was mostly absent under the Constant-Jam condition. Instead, its effect was assessed separately by comparing Constant-Jam with each of the other conditions using pairwise Wilcoxon signed-rank tests, with Bonferroni correction.

Latency to the first echo event was analysed using survival analysis, allowing trials in which fish did not initiate echoing during the observation period to be included in the analysis. These trials were treated as right-censored at the end of the 30-s observation period. Kaplan-Meier curves were used to describe the distribution of echo initiation times, and differences among conditions were assessed using an overall log-rank test, followed by pairwise log-rank tests with Bonferroni correction.

To quantify the consistency of individual behavioural responses across experimental conditions, repeatability was estimated using Gaussian linear mied-effects models (LMMs). Separate models were fitted for the proportion of time fish spent echoing and the mean robot-fish distance. In each model, individual identity was included as a random intercept to account for repeated measurements of the same fish, while treatment was included as a fixed effect. Repeatability (R) was calculated as the proportion of the total variance attributable to differences between individuals:

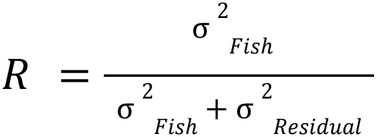

where σ^2^ _*Fish*_ represents the between-individual variance and σ^2^ _*Residual*_ the residual variance. For echoing behaviour, repeatability was estimated both using the original proportion values and after logit transformation. These estimates were calculated separately using data from three treatment conditions (Jam-Echo, Direct-Echo and Jam-Playback) and from all four treatment conditions, including Constant-Jam, to evaluate the influence of persistent jamming on individual consistency. For robot-fish distance, repeatability was estimated across the four treatment conditions. For each repeatability estimate, 95 % confidence intervals were calculated using parametric bootstrapping with 500 simulated datasets.

More residuals were inspected visually and using Shapiro-Wilk tests to assess deviations from normality. Although slight deviations from normality were observed for the models of echoing behaviour, these were considered in relation to the repeatability estimates obtained after logit transformation.

Finally, to investigate whether individual differences in echoing behaviour were associated with morphological traits, SL and BCS were each included separately as fixed effects in additional LMMs. These models used data from the three treatment conditions (Jam-Echo, Direct-Echo and Jam-Playback), excluding Constant-Jam, and included treatment as a fixed effect and individual fish identity as a random intercept. The significance of each morphological trait was assessed using a Wald z-test, calculated as the estimated coefficient divided by its standard error.

## Results

To assess how the robot’s electrical signaling regime influenced fish behaviour, we quantified robot-fish distance, the proportion of time individual fish spent echoing the robot’s EODs, and the latency to the first echo event across baseline and treatment conditions.

Robot-fish distance differed significantly across all five conditions (Friedman test: χ^2^ = 12.32, *p* = 0.015; Fig. 4A). Pairwise comparisons showed that distances during Constant-Jam differed significantly from those during Direct-Playback (*W* = 10.0, *p* = 0.003), Direct-Echo (*W* = 19.0, *p* = 0.018) and Jam-Echo (*W* = 12.0, *p* = 0.004). No significant difference was detected between Constant-Jam and Jam-Playback (*W* = 33.0, *p* = 0.135). None of the pairwise comparisons among Direct-Playback, Direct-Echo, Jam-Echo and Jam-Playback was significant (all *p* > 0.09).

**Figure 4:**
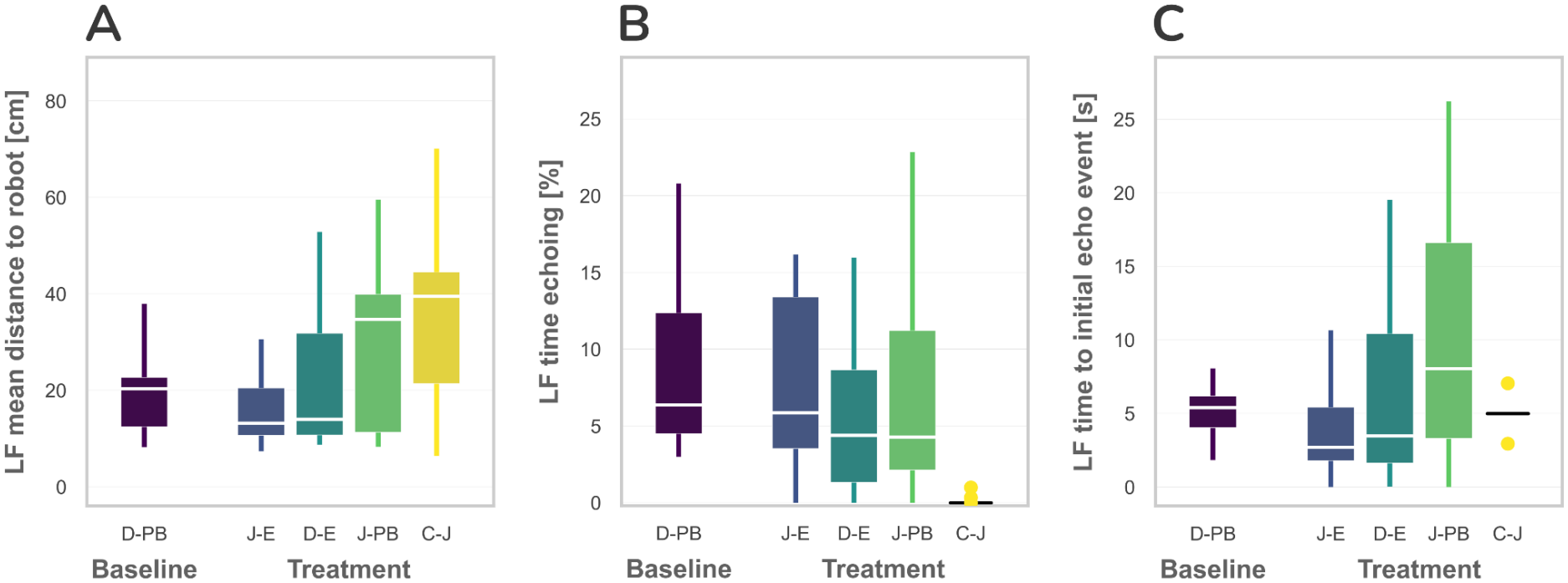
Locomotor and electrical responses of *Mormyrus rume* (n = 15) to different experimental robot behaviours. **A** Mean distance (cm) between each live fish (LF) and the electrogenic robot during the baseline condition (Direct-Playback, D-PB) and the four experimental treatment conditions (Jam-Echo, J-E; Direct-Echo, D-E; Jam-Playback, J-PB; Constant-Jam, C-J; condition duration = 30 s). For each fish, mean distance was calculated from frame-by-frame distance measurements across the 30-s condition. **B** Proportion of time (%) each LF spent echoing the robot’s electrical discharges during each condition, calculated as the summed duration of all echo events relative to the total condition duration. **C** Latency (s) from the start of each baseline or treatment condition to the first echo event by the LF. The same 15 fish were measured in all five conditions. Boxes represent the interquartile range (IQR; 25th–75th percentiles), with the horizontal white line indicating the median. Whiskers extend to the most extreme data points within 1.5 × IQR of the lower and upper quartiles. Outliers are shown as coloured dots. In panel B, two outliers from the J-E and D-E treatments exceed the displayed y-axis limit of 30% and are therefore not visible.

The proportion of time fish spent echoing did not differ significantly among the Direct-Playback, Direct-Echo, Jam-Echo and Jam-Playback conditions (Friedman test: χ^2^ = 7.11, *p* = 0.068; Fig. 4B). In contrast, pairwise comparisons showed that fish spent a significantly greater proportion of time echoing in each of these four conditions than during Constant-Jam (Direct-Playback: *W* = 0.0, *p* < 0.001; Direct-Echo: *W* = 0.0, *p* = 0.004; Jam-Echo: *W* = 0.0, *p* = 0.004; Jam-Playback: *W* = 0.0, *p* = 0.006). Only two focal fish displayed any echo events during Constant-Jam.

Latency to the first echo event differed significantly among the five conditions (overall log-rank test: χ^2^ = 33.36, *p* < 0.001; Fig. 4C). Pairwise comparisons showed that latency was significantly longer during Constant-Jam than during Direct-Playback (χ^2^ = 25.10, *p* < 0.001), Direct-Echo (χ^2^ = 20.27, *p* < 0.001), Jam-Echo (χ^2^ = 21.57, *p* < 0.001) and Jam-Playback (χ^2^ = 15.10, *p* < 0.001). Among the remaining conditions, latency differed significantly only between Direct-Playback and Jam-Playback (χ^2^ = 8.15, *p* = 0.004); all other pairwise comparisons were non-significant (all *p* > 0.1).

### Behavioural repeatability across treatments

The proportion of time individual fish spent echoing the robot’s EODs showed high repeatability across the three treatment conditions Direct-Echo, Jam-Echo and Jam-Playback (adjusted R = 0.85, 95% CI: 0.67–0.94; logit-transformed R = 0.88, 95% CI: 0.73–0.95; Fig. 5A). Both estimates had confidence intervals excluding zero, indicating consistent differences among individuals. Although residual diagnostics indicated slight deviations from normality, repeatability estimates were similar following logit transformation. When Constant-Jam was included, repeatability was lower (adjusted R = 0.56, 95% CI: 0.23–0.75; logit-transformed R = 0.59, 95% CI: 0.26–0.77). Nevertheless, both estimates remained above zero, indicating that individual differences in echoing behaviour were still detectable across all four conditions, although less pronounced than when Constant-Jam was excluded.

**Figure 5:**
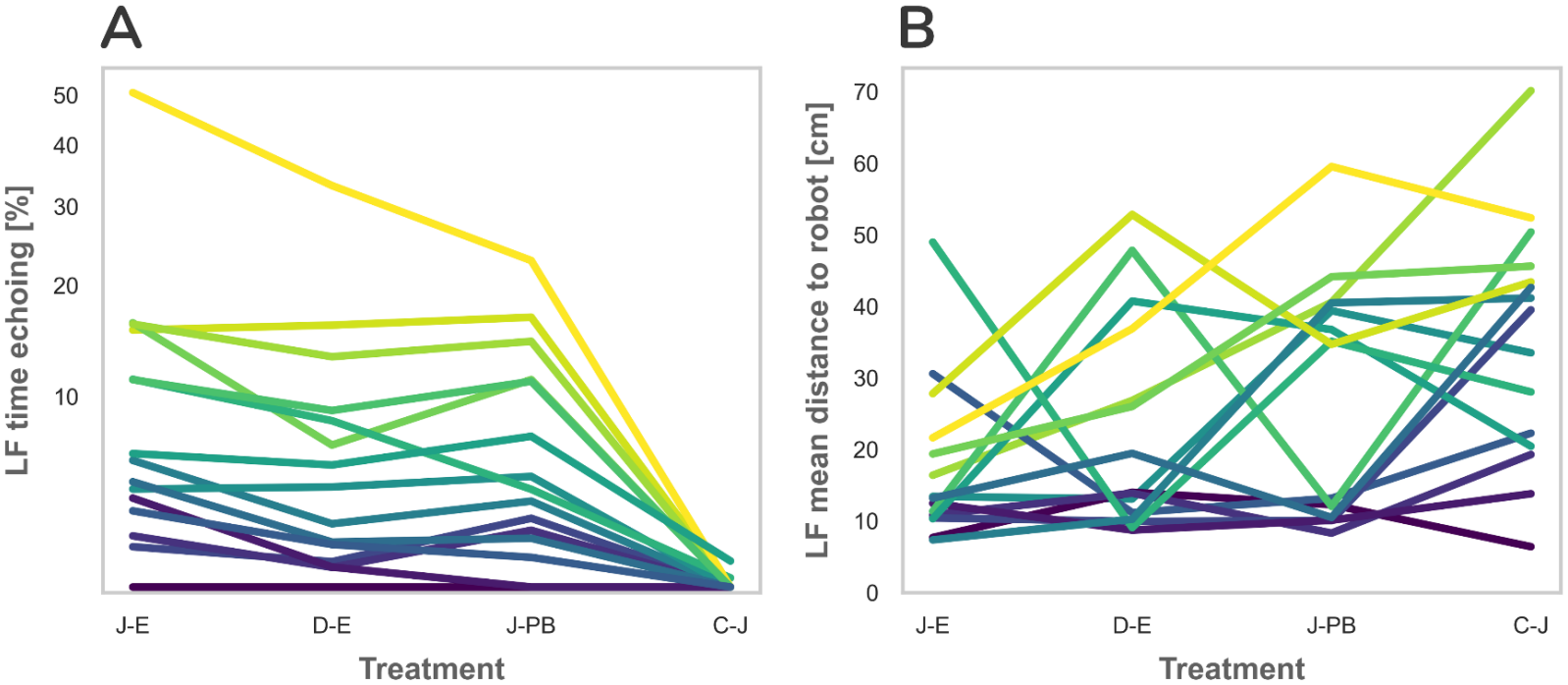
Individual consistency in electrical and spatial behaviour of *Mormyrus rume* (n = 15) across experimental treatment conditions. **A** Proportion of time [%] each individual fish spent echoing the robot’s electrical discharges across the four treatment conditions (Jam-Echo, J-E; Direct-Echo, D-E; Jam-Playback, J-PB; Constant-Jam, C-J). Repeatability was high when considering the three conditions without C-J (adjusted R = 0.85, 95% CI: 0.67–0.94; logit R = 0.88, 95% CI: 0.73–0.95), and lower when C-J was included (adjusted R = 0.56, 95% CI: 0.23–0.75; logit R = 0.59, 95% CI: 0.26–0.77). **B** Mean distance [cm] between each individual fish and the robot across the treatment conditions. Repeatability of distance was low (adjusted R = 0.29, 95% CI: 0.01–0.54). Each fish is represented by a distinct colour within each panel; colours are assigned independently between panels.

Neither standard length (SL) nor body condition score (BCS) was significantly associated with the proportion of time spent echoing in the three conditions excluding Constant-Jam (SL: Wald z = 0.23, p = 0.817; BCS: Wald z = 0.71, p= 0.478).

In contrast to echoing behaviour, robot-fish distance showed relatively low repeatability across the four treatment conditions (adjusted R = 0.29, 95% CI: 0.01–0.54; Fig. 5B). The confidence interval approached zero, indicating comparatively weak consistency and more variation in individual spacing behaviour across treatments.

## Discussion

Interactive electrical signaling in mormyrids has long been hypothesised to function as a jamming avoidance strategy analogous to the classical jamming avoidance response (JAR) of South American weakly electric fish. Here, we experimentally tested this hypothesis by exposing fish to different robot signaling and jamming regimes designed to disentangle the effects of recent and persistent signal interference on echoing behaviour. A key advantage of this approach was the use of an electrogenic biomimetic robot capable of detecting and responding to fish EODs in real time. This allowed us to manipulate the timing and persistence of electrical interference while maintaining a responsive, closed-loop interaction with the fish. Our results provide no evidence for the initial hypothesis that the mormyrid echo response primarily reflects a direct response to recent jamming. Instead, persistent interference markedly suppressed interactive electrical behaviour, whereas transient jamming neither increased the likelihood nor the overall extent of echoing.

If echoing served as an immediate countermeasure against signal interference, fish would be expected to initiate echo events more rapidly following jamming and to exhibit increased levels of echoing under jamming treatments. Neither prediction was supported. The latency to the first echo event did not differ between the Direct-Playback baseline condition and the Jam-Echo and Direct-Echo treatments. Furthermore, jamming prior to a static playback sequence (Jam-Playback treatment) significantly delayed the onset of the first echo compared to direct playback, while constant jamming further delayed and almost completely suppressed echoing behaviour. Consistent with this interpretation, the overall proportion of time fish spent echoing did not differ among playback and echo trials, regardless of whether robot behaviour was preceded by jamming. Only constant jamming of the fish’s EODs markedly altered behavioural expression, with only two out of 15 tested individuals exhibiting any echo events under this condition. Together, these findings indicate that echoing is not triggered as an immediate response to recent jamming events. Rather than promoting interactive electrical behaviour, strong and persistent interference appears to hinder its initiation and expression, whereas moderate or transient jamming has little effect on its overall occurrence.

These findings therefore suggest that the adaptive significance of interactive electrical behaviour lies elsewhere. One possible explanation is that, unlike South American Gymnotiformes, mormyrids may not require an immediate jamming avoidance response to preserve active electrolocation. Whereas Gymnotiformes emit highly regular EODs that increase the likelihood of repeated signal overlap (Capurro & Malta, 2004), African mormyrids produce considerably more variable inter-discharge intervals (Moller, 1995), substantially reducing the probability of mutual jamming. Accordingly, mutual jamming appears to be rare in both pairs and groups of mormyrids (Heiligenberg, 1976; Weimar et al., 2025). Moreover, *Gnathonemus petersii* can reliably electrolocate even under conditions of continuous EOD overlap (Schumacher et al., 2016), suggesting that preserving electrolocation is unlikely to be the primary function of interactive electrical signaling.

We previously proposed (Weimar et al., 2025) that echoing and EOD synchronisation may represent a *communicative* jamming avoidance strategy (C-JAS), reducing interference at the level of electrocommunication rather than electrolocation. Knollenorgan electroreceptors, which are highly sensitive to conspecific EODs and mediate electrocommunication, project to the nucleus of the electrosensory lateral line lobe (nELL) in the hindbrain, where their signals are relayed to higher brain centres. To prevent interference from self-generated EODs, an internal copy of the EOD motor command (corollary discharge) activates an inhibitory pathway that suppresses the activity of nELL neurons and thus the processing of knollenorgan signals (Bell & Grant, 1989; Baker et al., 2013). This inhibition is brief, suppressing the processing of knollenorgan input for approximately 2 ms following the EOD motor command in species with short EODs, although its timing and duration vary among mormyrid species (Bell & Grant, 1989; Fukutomi & Carlson, 2020). Consequently, conspecific EODs arriving within this brief period may not be effectively processed by the receiving fish. Precisely timed mutual echo responses may thus increase the likelihood that a partner’s signal arrives outside this period of reduced sensitivity, thereby facilitating the exchange and assessment of socially relevant electrical signals. Within this framework, the strong suppression of echoing observed during the Constant-Jam treatment may reflect repeated overlap between robot discharges and periods of reduced knollenorgan sensitivity in the focal fish, thereby limiting signal detectability and communicative value. This mechanism may also account for the increased distances fish maintained towards the robot under constant jamming and the near absence of interactive electrical behaviour. If the robot’s EODs cannot be reliably detected or assessed in a social context, it may effectively become a less salient stimulus, reducing the motivation for both electrical and spatial interaction. In this sense, continuous jamming may render the robot functionally similar to an electrically silent stimulus, which elicits substantially less following behaviour in *M. rume* (Worm et al., 2021).

Nevertheless, spatial following may not depend exclusively on electrical signals. Mormyrids possess a mechanosensory lateral line system, which could potentially allow them to detect hydrodynamic cues generated by moving objects (Szabo, 1965; Webb, 2023). Although its functional significance in weakly electric fish remains poorly understood, *M. rume* has been observed following a mobile dummy fish to some extent even when it emitted no electrical signals, sometimes closely reproducing its swimming trajectory (Worm et al., 2017). The authors suggested that lateral-line input may contribute to this behaviour. Similarly, hydrodynamic cues generated by the moving fish replica may have allowed fish in our study to maintain some spatial contact with it under constant jamming, despite the reduced availability of its electric signals. A potential contribution of mechanosensory information to tracking behaviour is also supported by recent findings in the weakly electric gymnotiform *Apteronotus albifrons* (Aydin et al., 2026).

Our second hypothesis predicted that interactive electrical behaviour facilitates social cohesion, which would be reflected in reduced robot-fish distances during both Jam-Echo and Direct-Echo treatments. In our previous study, higher rates of echoing and EOD synchronisation were associated with closer proximity and more coordinated movement between conspecifics, supporting the idea that these behaviours contribute to social attention and group cohesion (Weimar et al., 2025). In the present experiment, however, we found no statistically significant differences in the distances maintained towards the robot among the playback and echo treatments. Nevertheless, the observed trends were broadly consistent with the earlier findings: fish tended to remain closer to the robot during echo treatments, whereas distances varied more among individuals under Jam-Playback and were greatest during constant jamming (Fig. 4A). Although these patterns should be interpreted cautiously, they suggest that interactive electrical signaling may promote spatial association under some conditions, while strong and persistent interference can reduce both electrical and spatial engagement with a social partner.

An additional finding of this study is the marked difference in repeatability between electrical and spatial behaviour. When excluding the Constant-Jam treatment, the proportion of time individual fish spent echoing the robot’s EODs was highly repeatable across treatments. This indicates that individuals differed consistently in their tendency to engage in interactive electrical signaling across these conditions. Consistent individual differences in social responsiveness have also been documented in other teleosts, including guppies interacting with biomimetic robots (Bierbach et al., 2018). More broadly, individual behavioural tendencies, such as boldness and sociability, have been linked to the emergence of leadership and differences in spatial positioning within fish shoals (Harcourt et al., 2009; Jolles et al., 2017). Although our experimental design does not allow us to assign social roles to individual fish, these findings suggest that stable individual behavioural tendencies may also contribute to variation in interactive electrical behaviour. The absence of relationships with body size or condition further suggests that these differences were not simply attributable to morphological variation.

The reduction in repeatability when including the Constant-Jam treatment indicates that this extreme interference condition disrupted otherwise consistent individual response patterns, consistent with the strong suppression of echoing observed under persistent jamming. This illustrates that the expression of individual behavioural differences can depend on the prevailing environmental context (Bell et al., 2009; Killen et al., 2016). In contrast, distances maintained from the robot showed considerably lower repeatability across treatments, suggesting that spatial positioning was more context-dependent than echoing in our experimental setting. This is consistent with the treatment-dependent changes in spacing behaviour, particularly the increased distances observed during the Jam-Playback and Constant-Jam treatments. This difference may reflect the distinct functions of the two behavioural components: echoing represents a relatively specific response to electrical signals, whereas spatial positioning may integrate information from multiple sensory modalities, including electrical and hydrodynamic cues, as well as other social and environmental influences. Thus, an individual’s tendency to engage in echoing may represent a relatively stable behavioural characteristic under conditions permitting communication, whereas spatial positioning remains flexible and responsive to changes in the sensory and communicative environment.

Taken together, our findings do not support the hypothesis that echoing primarily functions as a direct JAR in mormyrids. Prior jamming did not lead to earlier or more extensive echoing, and continuous jamming almost completely suppressed this behaviour rather than increasing it. Instead, our results suggest that echoing is not primarily driven by the need to avoid ongoing electrical signal interference and may have a communicative function, potentially contributing to social interaction and cohesion. The proposed *communicative* jamming avoidance strategy (C-JAS) offers one possible framework for understanding this function, although its underlying mechanisms and adaptive benefits remain to be established. More broadly, our study demonstrates the potential of responsive electrogenic biomimetic systems to move beyond playback experiments and experimentally investigate the behavioural responses of weakly electric fish to complex, temporally structured electrical interactions.

## Author Contributions

**Nils Weimar:** Conceptualization, Data Curation, Formal analysis, Investigation, Methodology, Project administration, Software, Validation, Visualization, Writing - original draft, Writing - review & editing. **Moritz Maxeiner:** Data Curation, Methodology, Software, Validation. **Mathis Hocke:** Data Curation, Methodology, Software, Validation. **Emily M. Wong:** Investigation, Software. **Tim Landgraf:** Funding acquisition, Project administration, Supervision. **Gerhard von der Emde:** Conceptualization, Funding acquisition, Methodology, Project administration, Resources, Supervision, Writing - review & editing.

## Data Availability

All raw video recordings, tracking data, electrical signal data and the processed data sets underlying the results presented in this study will be made publicly available on Zenodo upon publication.

## Acknowledgements

This study was funded by the Deutsche Forschungsgemeinschaft (DFG, German Research Foundation), project numbers EM 43/21-1 and LA 3534/4-1.

